# Spatially resolved host and microbial RNA profiling in FFPE tissues

**DOI:** 10.64898/2026.12.03.771104

**Authors:** Shujie He, Gaocai Li, Fu Gao, Deguang Song, Dejiang Wang, Xiangjun Di, Liyun Lin, Junyi Xu, Miraal Maqsood, Haris Mirza, Noah W. Palm, Yang Liu

## Abstract

Archived formalin-fixed, paraffin-embedded (FFPE) tissues provide an important resource for studying host-microbiome relationships, but recovering spatially resolved microbial transcripts from fixed specimens remains challenging. Here, we developed microDBiT-FFPE, a deterministic microfluidic barcoding workflow that combines bacterial cell-wall permeabilization, in situ RNA polyadenylation, oligo(dT)- and random-primed capture, and rRNA depletion to profile host and microbial RNAs within the same FFPE section. In colon tissue from gnotobiotic mice carrying a defined 22-species community, the method recovered host and bacterial transcripts at 50-µm spatial resolution, showed concordant profiles across replicate sections, and yielded species-level RNA profiles broadly concordant with bulk metagenomic measurements. Gene-level maps revealed spatial heterogeneity in bacterial RNA signals and their correlations with host transcripts. Application to a dextran sulfate sodium colitis model captured differences in microbial RNA distributions and host transcriptional programs between control and treated sections. We also profiled host and microbial RNAs in two archived human colon specimens. The microDBiT-FFPE workflow extends joint host-microbiome transcript analysis to preserved tissues and provides a framework for investigating microbial transcriptional patterns in their anatomical context.

## Introduction

The intestinal microbiome plays essential roles in tissue homeostasis, immune regulation, and disease pathogenesis^1,2^. Within the gastrointestinal tract, microorganisms occupy distinct anatomical niches shaped by nutrient availability, host-derived signals, and interactions among microbial species^3,4^. These local environments influence microbial community composition, gene expression, and metabolic activities, yet such spatial variation is largely obscured by conventional bulk analyses.^5^ Spatially resolved profiling of intestinal microbial communities is therefore essential for understanding their functional organization and relationships with the host in health and disease.

Spatial transcriptomic technologies have revolutionized tissue-level molecular analysis by enabling gene expression to be examined within its native anatomical context^6^. Microbiome-oriented approaches have extended spatial measurements to bacterial taxa and transcripts, including sequencing-based spatial host-microbiome methods and multiplexed imaging strategies^7–11^. However, tissue fixation, RNA fragmentation, restricted accessibility of bacterial RNA, and the high abundance of ribosomal RNA complicate analysis of microbial transcripts in formalin-fixed, paraffin-embedded (FFPE) specimens. Recent FFPE-compatible methods, including spRandom-seq^12^ and Ex-spRandom^13^, have demonstrated that host and microbial RNAs can be recovered from fixed tissues. These advances increase the importance of defining the analytical performance and distinct applications of each platform, particularly in specimens with known microbial composition and in inflammatory tissue contexts.

We recently developed microDBiT^14^, a spatial transcriptomic method for simultaneous profiling of host and microbial RNAs in intestinal tissues. However, extending this capability to formalin-fixed, paraffin-embedded (FFPE) tissues presents additional challenges, including RNA fragmentation, chemical crosslinking, and reduced accessibility of microbial transcripts. Addressing these limitations would enable spatial host–microbiome profiling in archived clinical specimens. Here, we present microDBiT-FFPE, a spatial transcriptomic platform that enables simultaneous profiling of microbial and host RNAs within the same FFPE tissue section. By integrating in situ RNA polyadenylation and random-primed transcript capture with deterministic microfluidic barcoding, microDBiT-FFPE enables the spatially resolved characterization of microbial transcriptional profiles alongside host gene expression in preserved tissues. We evaluated this workflow in a gnotobiotic mouse model colonized with a defined 22-member bacterial consortium, examined the spatial distribution of microbial transcripts and host gene expression in a DSS-induced colitis model, and tested feasibility in two archival human colon specimens. Our emphasis is on the method’s ability to recover and spatially localize microbial RNAs together with host transcriptional profiles in preserved tissues.

## Results

### Development of microDBiT-FFPE

To extend spatial host-microbe transcriptomic profiling to archived FFPE specimens, we developed microDBiT-FFPE, an adaptation of the DBiT microfluidic barcoding framework optimized for formalin-fixed, paraffin-embedded tissues (**Figure 1A**). The method addresses three major challenges in FFPE microbiome profiling: limited accessibility of bacterial RNA, inefficient recovery of fragmented transcripts, and the predominance of ribosomal RNA (rRNA). Following deparaffinization, tissue sections were stabilized with methacarn and treated with lysozyme to facilitate bacterial cell wall permeabilization and RNA accessibility. Host and bacterial RNAs were then polyadenylated in situ to enable their capture using biotinylated oligo(dT) primers, irrespective of endogenous polyadenylation status. Random-primed reverse transcription was incorporated to further improve the recovery of fragmented and non-polyadenylated transcripts^15^. Spatial barcodes were subsequently introduced through two sets of orthogonal microfluidic channels, assigning a unique combinatorial barcode to each spatial location (**Figure S1**). Following spatial barcoding, crosslinks were reversed, and biotin-containing cDNA products were isolated using streptavidin affinity enrichment. The recovered cDNAs underwent template switching and PCR amplification, followed by depletion of host rRNA-derived sequences, further cDNA amplification, library preparation, and sequencing. By integrating FFPE-compatible tissue processing, complementary RNA capture strategies, and deterministic spatial barcoding, microDBiT-FFPE enables simultaneous profiling of host and microbial transcriptomes within the same FFPE tissue section.

**Figure 1.**
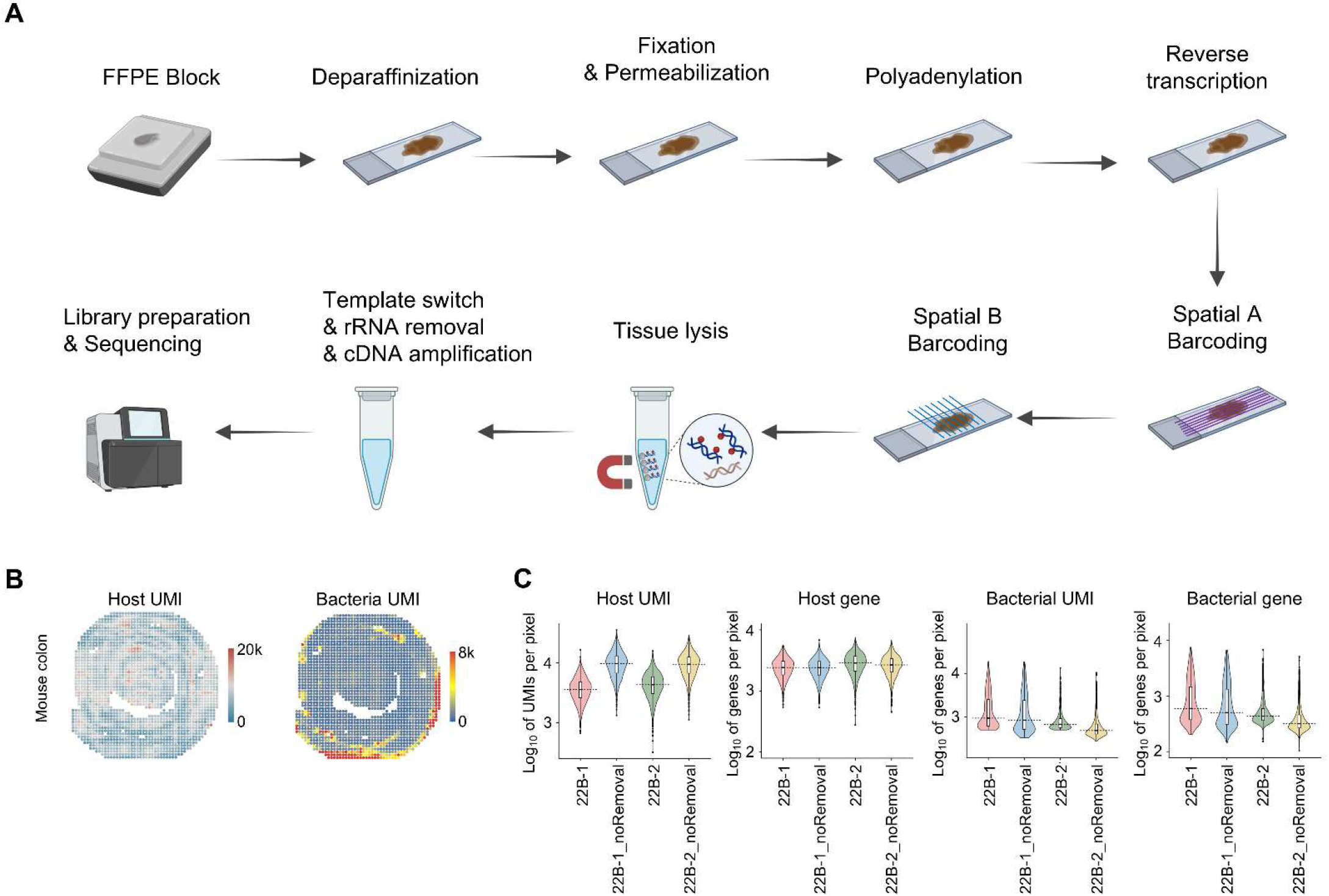
Overview and performance of microDBiT-FFPE for joint spatial profiling of host and microbial transcriptomes. **(A)** Schematic of the experimental workflow. FFPE tissue sections undergo deparaffinization, tissue stabilization and permeabilization, RNA polyadenylation, reverse transcription, and two sequential rounds of spatial barcoding. Following tissue lysis and cDNA purification, template switching and initial cDNA amplification are performed, followed by host rRNA depletion, further cDNA amplification, library preparation, and sequencing. **(B)** Representative spatial maps of host and bacterial unique molecular identifier (UMI) counts in a gnotobiotic mouse colon section. **(C)** Violin plots showing log₁₀-transformed host UMI counts, host gene counts, bacterial UMI counts, and bacterial gene counts per selected spatial pixel (left to right) for 22B-1 and 22B-2, with and without rRNA depletion.

### Performance of microDBiT-FFPE in gnotobiotic mouse colon

We first evaluated the performance of microDBiT-FFPE in colon tissue sections from gnotobiotic mice colonized with a defined community of 22 bacterial species, comprising both Gram-positive and Gram-negative bacteria (22B, Figure 2A, Table S1). Tissue sections were profiled at 50-µm spatial resolution. Spatial maps of host and bacterial transcript counts revealed distinct distribution patterns, with host transcripts broadly distributed throughout the colon tissue and bacterial transcripts preferentially enriched along the luminal surface (**Figure 1B**).

**Figure 2.**
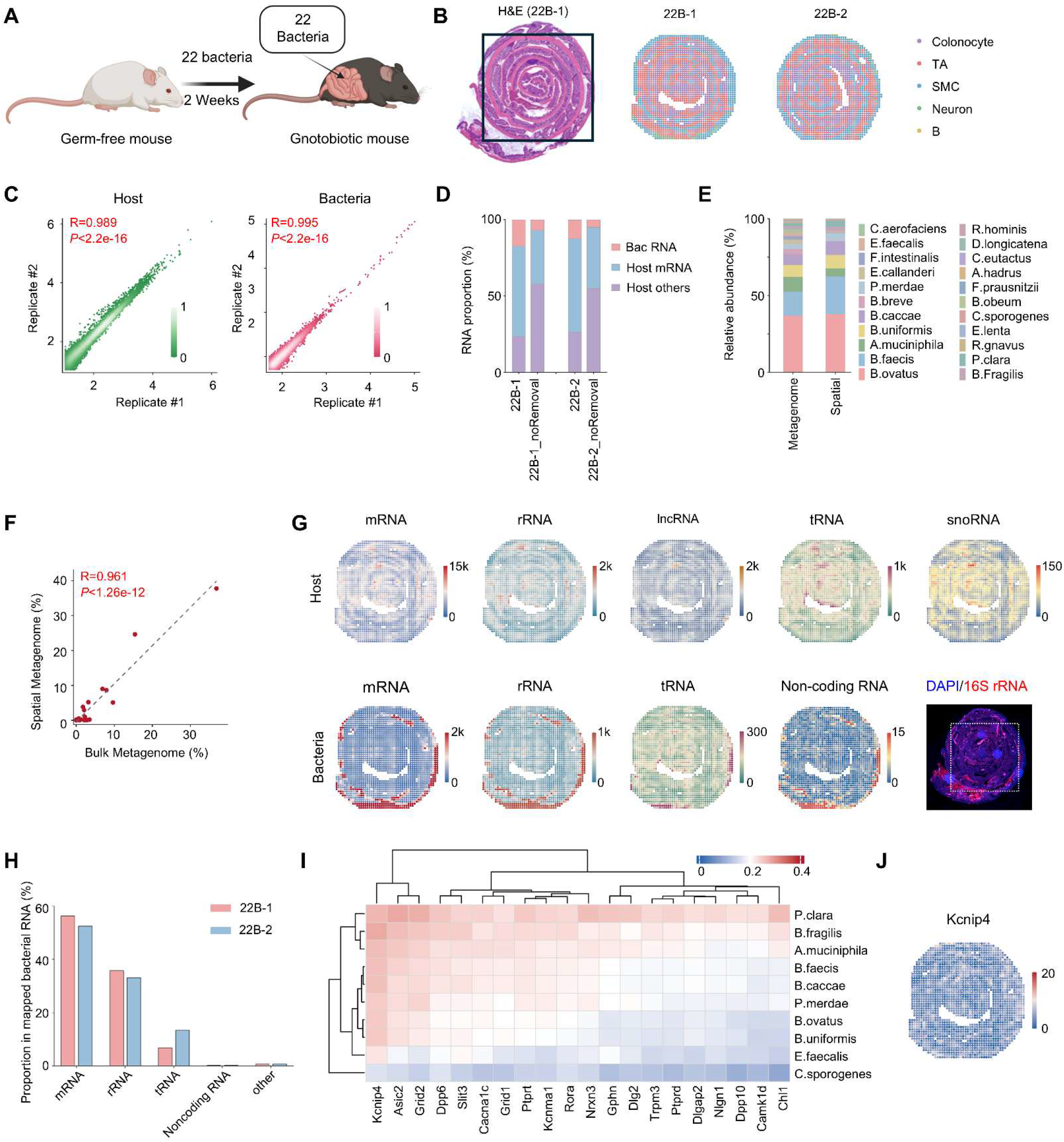
Spatial mapping of host and bacterial transcriptomes in gnotobiotic mouse colon. **(A)** Experimental design. Germ-free mice were colonized with a defined 22-member bacterial consortium for two weeks. **(B)** H&E-stained colon section and spatial annotations of colonocyte, transit-amplifying (TA), smooth muscle cell (SMC), neuronal, and B cell-associated populations in 22B-1 and 22B-2. The box outlines the profiled region. **(C)** Reproducibility of host (left) and bacterial (right) transcript abundance between two replicates, with correlation coefficients of 0.989 and 0.995, respectively (both P < 2.2 × 10⁻¹⁶). **(D)** Relative proportions of bacterial RNA, host mRNA, and other host RNA in two replicates processed with or without host rRNA depletion. **(E)** Relative bacterial DNA abundances measured by bulk metagenomic sequencing and relative bacterial RNA abundances measured by spatial profiling. Colors indicate individual bacterial taxa. **(F)** Correlation between bacterial relative abundances measured by bulk metagenomic sequencing and bacterial RNA abundances measured by spatial profiling (r = 0.961, P < 1.26 × 10⁻¹²). **(G)** Spatial distributions of representative host RNA classes (top) and bacterial RNA classes (bottom), alongside 16S rRNA FISH staining (bottom right). **(H)** Proportions of mapped bacterial RNA assigned to mRNA, rRNA, tRNA, noncoding RNA, and other RNA categories. **(I)** Hierarchically clustered heatmap of spatial associations between bacterial RNA abundance and selected host genes related to neuronal function. **(J)** Spatial expression map of the host gene *Kcnip4*.

We next established an integrated computational framework for joint analysis of host and bacterial spatial transcriptomic data (**Figure S2**). For samples with a defined microbial composition, quality-filtered reads were aligned to a combined reference containing the host genome and the genomes of the known bacterial species. For samples with an undefined microbial composition, reads that did not align to the host genome were classified using Kraken2 to identify bacterial species and construct a customized microbial genome reference for downstream analysis.^16^ In the two profiled 22B replicates, average host UMI counts were 10,423 and 10,034 per spatial pixel, respectively, while bacterial UMI counts averaged 2,635 and 1,539 per pixel (**Figure 1C**). Host and bacterial transcript profiles were strongly correlated between replicates (r = 0.989 and r = 0.995, respectively; **Figure 2C**). Post-amplification host rRNA depletion increased the relative representation of bacterial RNA in the sequencing data (**Figure 2D**). Species-level relative microbial RNA abundances showed broad agreement with relative abundances measured by bulk metagenomic sequencing of intestinal contents (r = 0.961; **Figures 2E and 2F**).

By combining oligo(dT)- and random-primed RNA capture, microDBiT-FFPE enabled broad transcriptome profiling across multiple RNA classes. For the host transcriptome, mapped reads were predominantly derived from mRNA, with additional contributions from rRNA, lncRNA, tRNA, and other RNA classes (**Figure 2G**). Similarly, bacterial transcripts encompassed mRNA, rRNA, tRNA, and other non-coding RNAs (**Figures 2G and 2H**). The spatial distribution of selected RNA classes was not uniform across the colon section. The spatial distribution of microbial RNA signals was consistent with 16S rRNA fluorescence in situ hybridization (FISH) (**Figure 2G**). The distributions of mean UMI counts per gene showed similar abundance patterns for host and bacterial transcripts, with most genes having mean UMI counts of 1–4 and a small subset exhibiting higher transcript counts (**Figure S3A).**

We next assessed associations between bacterial species-level RNA abundance and selected host transcripts. The spatial correlation patterns differed among taxa: *P. clara exhibited relatively high association scores with Kcnip4, Asic2, Grid2, and Dpp6; several Bacteroides species showed more selective associations; and C. sporogenes exhibited low association scores with most displayed host genes* (**Figures 2I and 2J**). Corresponding analysis of lncRNAs identified relatively high association scores between *Bc1* and several taxa, including *P. clara*, while other lncRNAs showed weaker or more selective relationships (**Figures S3B and S3C**). To evaluate whether bacterial RNA capture compromised host transcript recovery, we examined the relationship between bacterial and host RNA abundance across spatial pixels. Bacterial UMI counts were positively correlated with both host UMI counts (Spearman’s ρ = 0.439) and the number of detected host genes (ρ = 0.407; both *P* < 2.2 × 10⁻¹²; **Figure S3D**). These correlations remained stable across sequencing depths ranging from 20 to 100 million reads (**Figure S3E**). Consistently, pixels with higher bacterial RNA abundance exhibited greater host transcript recovery and gene detection (**Figure S3F**), indicating that high bacterial RNA recovery was not associated with reduced host transcript recovery under the tested conditions. These observational associations may also reflect variation in tissue composition or local sequencing yield.

### Spatial and functional heterogeneity of the intestinal microbiome

To investigate microbial heterogeneity at the gene level, we selected *Bacteroides ovatus*, the most abundant bacterial species in the defined 22-species community, as a representative example (**Figure 2E**). Spatial mapping of representative mRNA, rRNA, and tRNA transcripts revealed distribution patterns across the colon tissue, demonstrating the ability of microDBiT-FFPE to resolve microbial gene expression beyond species-level identification (**Figure 3A, Figure S4**). We next examined spatial correlations between the ten most abundant *B. ovatus* genes and selected host transcripts (**Figure 3B**). Hierarchical clustering revealed gene-specific patterns of host–microbial transcriptional associations. Several bacterial genes, including *Bovatus_RS13255*, *Bovatus_RS09365*, and *Bovatus_RS04735*, exhibited broadly positive correlations with host transcripts, whereas *Bovatus_RS22455*, despite its high abundance, showed relatively weak correlations with most host genes (**Figure 3B**). These results suggest that spatial associations between microbial and host transcripts vary among bacterial genes and are not solely determined by transcript abundance.

**Figure 3.**
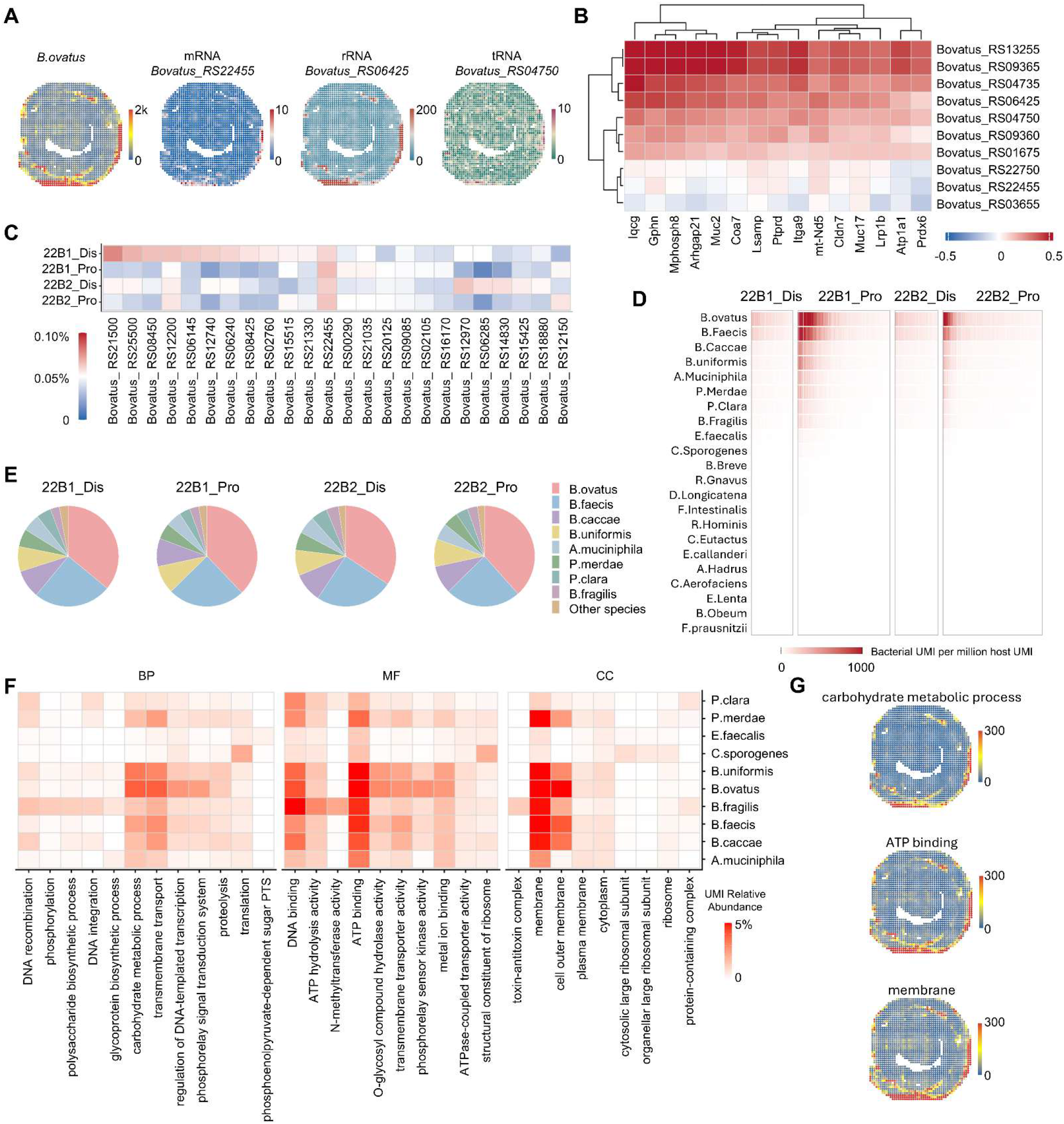
Spatially resolved bacterial transcription and functional profiles in mouse colon. **(A)** Spatial distributions of total *Bacteroides ovatus* transcripts and representative mRNA (*Bovatus_RS22455*), rRNA (*Bovatus_RS06425*), and tRNA (*Bovatus_RS04750*) transcripts. Colors indicate unique molecular identifier (UMI) counts per spatial pixel. **(B)** Hierarchically clustered heatmap showing spatial correlations between selected *B. ovatus* transcripts and host gene expression. **(C)** Relative abundances of selected *B. ovatus* transcripts across proximal and distal colon regions from 22B-1 and 22B-2. **(D)** Bacterial transcript abundances across proximal and distal colon regions from 22B-1 and 22B-2, expressed as bacterial UMIs per million host UMIs. Rows represent bacterial taxa. **(E)** Relative proportions of bacterial UMIs assigned to individual taxa across proximal and distal colon regions from 22B-1 and 22B-2. **(F)** Functional profiles of bacterial transcripts across taxa, organized into Gene Ontology biological process, molecular function, and cellular component categories. Colors indicate relative UMI abundance. **(G)** Spatial distributions of bacterial transcripts assigned to representative functional categories.

To investigate regional heterogeneity in microbial gene expression, we compared proximal and distal colon sections from two gnotobiotic replicates. Individual *B. ovatus* genes exhibited variable relative transcript abundances across the four tissue sections, revealing regional and inter-sample transcriptional heterogeneity (**Figure 3C**). At the species level, proximal sections exhibited higher bacterial RNA abundance relative to host RNA than distal sections in both samples (**Figure 3D**). Despite these differences, the overall relative microbial transcript composition was broadly conserved across the four sections, with *B. ovatus* and *B. faecis* consistently representing the dominant species, followed by *B. caccae*, *B. uniformis*, and *A. muciniphila* (**Figure 3E**). Spatial mapping of individual bacterial species further revealed heterogeneous distributions and localized enrichment across the colon tissue (**Figure S5**).

To characterize the functional transcriptional landscape of the intestinal microbiome, we annotated bacterial transcripts using Gene Ontology (GO) terms across biological process (BP), molecular function (MF), and cellular component (CC) categories. Species-resolved analysis revealed distinct functional transcriptional profiles across the microbial community. Transcripts associated with carbohydrate metabolism and transmembrane transport were prominently represented among several *Bacteroides* species, including *B. ovatus*, *B. uniformis*, *B. fragilis*, *B. faecis*, and *B. caccae*. DNA binding and ATP binding were prominent molecular function annotations, while membrane-associated transcripts were abundant within the cellular component category (**Figure 3F**). Spatial mapping of representative functional categories, including carbohydrate metabolic process, ATP binding, and membrane, revealed heterogeneous transcript distributions, with elevated signals concentrated along the tissue periphery (**Figure 3G**).

### Host and microbial RNA profiling in DSS-induced colitis

To assess microDBiT-FFPE in tissue with a more complex microbiota, we analyzed colon sections from specific-pathogen-free mice under control conditions or after dextran sulfate sodium (DSS) treatment (**Figure 4A**).^17^ After sequencing, reads were first aligned to the murine reference genome, and unmapped reads were taxonomically classified using Kraken2 (**Figure S2**). These assignments were used to build a curated microbiome reference for STAR-based microbial transcriptomic analyses, enabling joint mapping of host and bacterial transcripts (**Figures 4B and 4C**). Spatial maps and taxonomic summaries showed heterogeneous profiles among sections (**Figures S6A–S6C**).^18^ Phylogenetic and taxonomic analyses identified several abundant gut-associated bacterial species, including *Helicobacter apodemus*, *Simiaoa sunii*, *Helicobacter hepaticus*, *Brachyspira pilosicoli*, and *Mucispirillum schaedleri* (**Figures 4D and S6B**). DSS-treated sections exhibited differences in relative microbial RNA abundance for several species, including *S. sunii*, *Pseudoflavonifractor gallinarum*, *B. pilosicoli*, and *M. schaedleri* (**Figures 4E and S6C**). Several species also exhibited distinct RNA abundance patterns between proximal and distal regions of DSS-treated colons, including *Muribaculum intestinale*, *Duncaniella dubosii*, *Paramuribaculum intestinale*, and *Lactobacillus johnsonii* (Figure 4E). Spatial maps of *H. mastomyrinus* and *M. intestinale* also showed distinct patterns between control and DSS-treated sections (Figure 4F). Furthermore, highly expressed genes of *H. apodemus*, the most abundant species in DSS-treated samples, exhibited region-specific transcriptional patterns (**Figure 4G**).^19^

**Figure 4.**
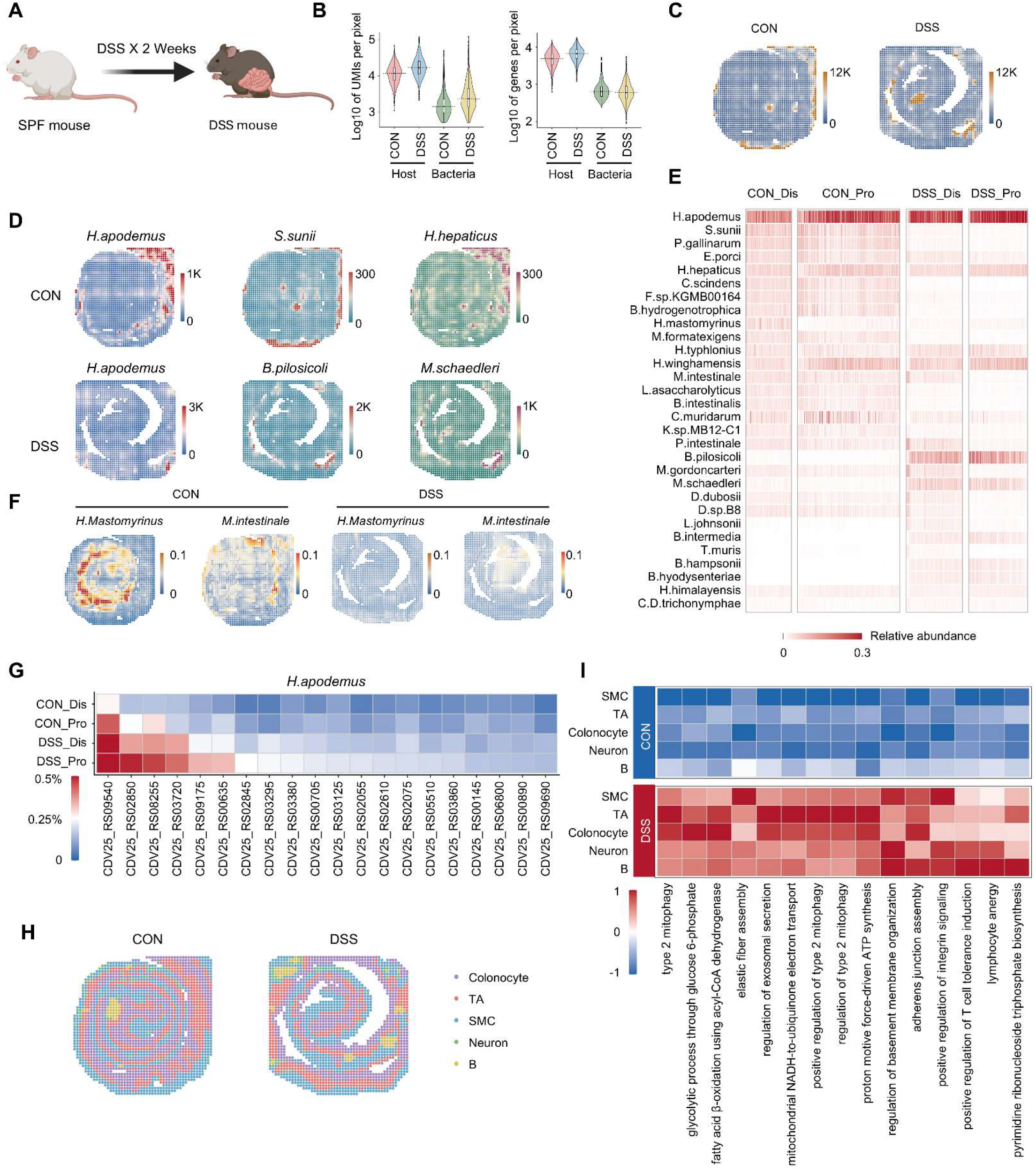
Spatial characterization of host and microbial transcriptomes in DSS-induced colitis. **(A)** Experimental design. SPF mice received DSS in drinking water to induce colitis, while control mice received regular drinking water. Colon tissues were collected, formalin-fixed, and paraffin-embedded for microDBiT-FFPE profiling. **(B)** Violin plots showing log₁₀-transformed host and bacterial UMI counts (left) and detected gene counts (right) per selected spatial pixel in control (CON) and DSS-treated samples. **(C)** Spatial maps of bacterial UMI counts in control and DSS-treated colon sections. **(D)** Spatial distributions of representative bacterial taxa in control (top) and DSS-treated (bottom) colon sections. Colors indicate bacterial UMI counts. **(E)** Heatmaps showing relative bacterial RNA abundances across proximal and distal colon regions in control and DSS-treated samples. Rows represent bacterial taxa. **(F)** Spatial relative abundances of *H. mastomyrinus* and *M. intestinale* in control and DSS-treated samples. **(G)** Relative abundances of selected *H. apodemus* transcripts across proximal and distal colon regions in control and DSS-treated samples. **(H)** Spatial annotations of host cell type-associated populations, including colonocytes, transit-amplifying cells, smooth muscle cells, neurons, and B cells. **(I)** Heatmaps summarizing selected host biological processes across annotated cell types in control and DSS-treated samples. Colors indicate scaled values.

The paired host data resolved major tissue-associated transcriptional profiles annotated as colonocytes, transit-amplifying cells, smooth muscle cells, neurons, and B cells (**Figure 4H**). We next compared GO-associated transcriptional profiles across host cell populations between control and DSS-treated tissues. Colonocytes and transit-amplifying (TA) cells in DSS-treated tissues exhibited elevated transcriptional signatures related to energy metabolism and mitochondrial function, including glycolysis, fatty acid β-oxidation, mitochondrial electron transport, and mitophagy. Increased scores were also observed for processes associated with tissue remodeling and cell adhesion, including elastic fiber assembly, basement membrane organization, adherens junction assembly, and integrin signaling. In B cells, DSS treatment was associated with elevated scores for immune regulatory processes, including lymphocyte anergy and T cell tolerance induction. These results reveal cell type-associated differences in metabolic, structural, and immune-related transcriptional programs during DSS-induced intestinal inflammation (**Figure 4I**).

To further characterize microbial spatial organization, we quantified spatial co-occurrence patterns within the complex microbial consortia of the colon. A fixed-fixed null model preserved each taxon’s spatial prevalence and the number of detected taxa per spatial pixel while estimating departures from randomized co-occurrence patterns (Methods)^20^. We next examined spatial associations among the 30 most prevalent bacterial species to examine differences in microbial community organization between conditions. Pairwise analysis revealed distinct patterns of bacterial co-association between control and DSS-treated colons (**Figure S6D**). In control tissues, bacterial species formed two major modules characterized by predominantly positive spatial associations within each module and negative associations between modules. In DSS-treated sections, this relatively well-defined organization was more heterogeneous, with the emergence of smaller submodules and altered interspecies associations. Notably, *P. intestinale*, *M. intestinale*, and *M. gordoncarteri*, which were positively associated with several *Helicobacter* species in control tissues, formed a distinct module with *D. dubosii* and *L. johnsonii* in DSS-treated tissues and exhibited predominantly negative associations with *Helicobacter* species (**Figure S6E**).

To further characterize changes in microbial spatial organization, we calculated a cumulative association Z-score (caZ-score) for each bacterial species across its pairwise spatial associations. DSS treatment was associated with species-dependent changes in cumulative association scores, with increased scores for *P. gallinarum*, *H. mastomyrinus*, *C. comes*, and *E. crossota*, and decreased scores for *P. faecalis* and *T. muris* (**Figure S7A**). Pairwise analysis of these bacterial species revealed substantial changes in both positive and negative spatial associations following DSS treatment, suggesting inflammation-associated reorganization of microbial community structure (**Figure S7B**). We next examined spatial correlations between bacterial RNA abundance and host gene expression. Compared with control tissues, DSS-treated tissues exhibited higher correlation scores between bacterial species and host mRNAs, particularly for *H. apodemus*, *H. hepaticus*, and *H. winghamensis*. These changes involved host genes associated with mucosal barrier function and tissue organization, including *Muc2*, *Muc17*, *Pigr*, and *Myh11* (**Figure S7C**). Host lncRNAs generally exhibited low association scores with bacterial species, although several lncRNAs, particularly *Gm15564*, showed increased correlation scores across multiple bacterial species following DSS treatment (**Figure S7D**).

### Application to archived human colon FFPE specimens

To evaluate the applicability of microDBiT-FFPE to archival clinical specimens, we profiled two archived human colon FFPE samples (H1 and H2) (**Figure 5A**). Despite the challenges associated with RNA fragmentation and degradation in FFPE tissues, microDBiT-FFPE successfully recovered both host and microbial transcripts while preserving their spatial correspondence with tissue architecture visualized by hematoxylin and eosin (H&E) staining. Host RNA was broadly detected across both tissue sections, whereas microbial RNA signals showed localized enrichment near portions of the mucosal or luminal tissue boundary (Figure 5B).

**Figure 5.**
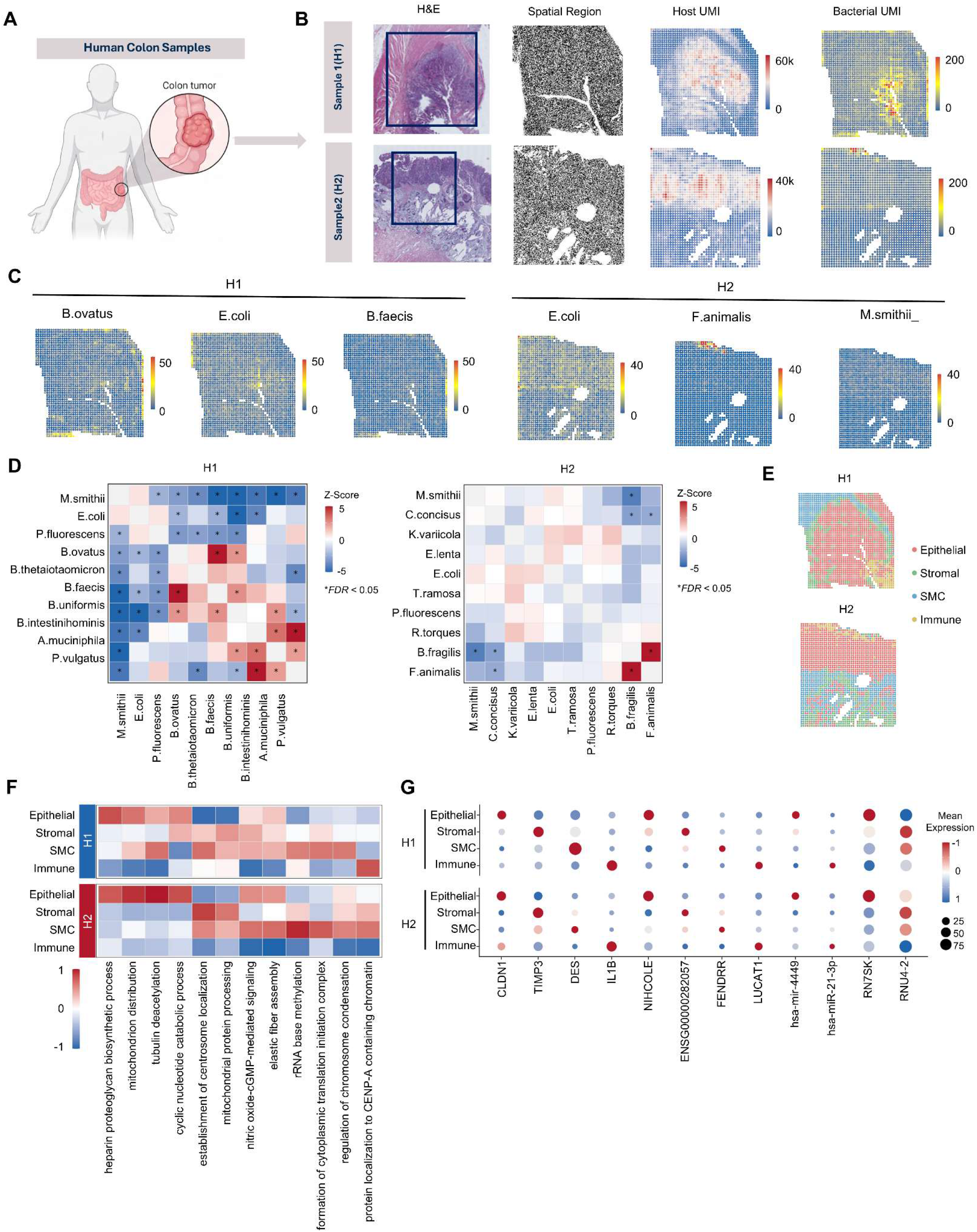
Spatial profiling of host and microbial transcriptomes in human colon FFPE tissue. **(A)** Study overview showing surgically resected human colon specimens. **(B)** H&E-stained images, binary masks delineating the spatial capture regions, and spatial maps of host and microbial UMI counts in two human colon FFPE specimens (H1 and H2). **(C)** Spatial distributions of representative microbial taxa in H1 (left three maps) and H2 (right three maps). **(D)** Pairwise microbial spatial association matrices for H1 (left) and H2 (right). Colors indicate association Z scores; asterisks denote significant associations after correction for multiple comparisons (false discovery rate, FDR < 0.05). **(E)** Spatial annotations of epithelial, stromal, smooth muscle, and immune cell-associated populations in two samples. **(F)** Heatmaps summarizing selected host biological processes across annotated cell type-associated populations in two samples. Colors indicate scaled scores. **(G)** Expression profiles of representative coding and noncoding RNA markers across host cell type-associated populations. Dot colors indicate scaled mean expression, and dot sizes indicate the percentage of spatial pixels expressing each transcript.

Species-level analysis revealed distinct spatial distributions of microbial transcripts within each specimen. In H1, RNA signals assigned to *Bacteroides ovatus*, *Escherichia coli*, and *Bacteroides faecis* exhibited distinct regional enrichment patterns. In H2, *E. coli* transcripts were more broadly distributed, whereas *Fusobacterium animalis* exhibited localized enrichment along the tissue boundary and the methanogenic archaeon *Methanobrevibacter smithii* showed relatively sparse RNA signals (**Figure 5C**). We next examined pairwise spatial associations among ten selected microbial taxa in each specimen. H1 exhibited a more structured pattern of interspecies associations, with significant positive associations among several *Bacteroides* species and predominantly negative associations between *M. smithii* and multiple bacterial species. In contrast, H2 exhibited fewer significant spatial associations, although a strong positive association was observed between *Bacteroides fragilis* and *F. animalis* (FDR < 0.05; **Figure 5D**).

Host spatial transcriptomic analysis identified four major cell type-associated populations: epithelial cells, stromal cells, smooth muscle cells (SMCs), and immune cells, each exhibiting distinct spatial distributions (**Figure 5E**). GO analysis revealed population-specific functional signatures, including proteoglycan biosynthesis, mitochondrial distribution, and cyclic nucleotide catabolism in epithelial regions, and mitochondrial protein processing, elastic fiber assembly, and nitric oxide–cGMP signaling in SMC-associated regions, with both conserved and specimen-specific patterns (**Figure 5F**). Representative coding and noncoding transcripts further distinguished the annotated populations, including the epithelial marker *CLDN1*, stromal-associated *TIMP3*, smooth muscle marker *DES*, and immune-associated *IL1B*. Noncoding RNAs, including *NIHCOLE*, *FENDRR*, *LUCAT1*, and several miRNAs, also exhibited cell type-associated detection patterns (**Figure 5G**). Spatial mapping of representative mRNA, lncRNA, snRNA, and miRNA transcripts further demonstrated the ability of microDBiT-FFPE to recover diverse host RNA classes from archival human tissues (**Figure S8A**). Lastly, we examined spatial associations between microbial RNA abundance and host mRNA and lncRNA expression. In both specimens, *M. smithii* and *E. coli* exhibited relatively high association scores with multiple host transcripts, whereas several *Bacteroides* species exhibited comparatively lower association scores. Additional specimen-specific differences were observed in both mRNA- and lncRNA-associated profiles, highlighting the heterogeneity of spatial host–microbial transcriptional relationships (**Figures S8B and S8C**).

## Discussion

Here, we developed microDBiT-FFPE, a spatial transcriptomic technology that enables simultaneous profiling of host and microbial RNAs within the same FFPE tissue section. By integrating bacterial cell wall permeabilization, in situ RNA polyadenylation, random-primed reverse transcription, and deterministic microfluidic barcoding, microDBiT-FFPE extends spatial host–microbiome transcriptomics to routinely preserved tissues. Compared with our previously developed Patho-DBiT technology^21^, microDBiT-FFPE expands the analytical capability of FFPE spatial transcriptomics to tissue-associated microbial communities. Relative to the original microDBiT workflow, the FFPE workflow incorporates deparaffinization, methacarn treatment, and adapted RNA recovery and crosslink reversal steps. Recent FFPE-compatible approaches, including spRandom-seq and Ex-spRandom, also support spatial microbial RNA profiling. The distinctive feature of microDBiT-FFPE is its integration of complementary RNA capture strategies with deterministic microfluidic barcoding; direct benchmarking across matched FFPE samples will be needed to establish comparative performance.

Using gnotobiotic mice colonized with a defined bacterial community, we demonstrated that microDBiT-FFPE captures diverse host and bacterial RNA classes, with species-level microbial RNA profiles showing broad agreement with bulk metagenomic measurements. Beyond taxonomic identification, the technology resolves spatial heterogeneity in microbial gene expression and functional transcriptional profiles. Application to DSS-induced colitis further revealed inflammation-associated changes in microbial spatial organization, host cellular transcriptional states, and host–microbial transcriptional associations. Importantly, profiling of archival human colon specimens demonstrated the feasibility of recovering spatially resolved microbial transcripts alongside host coding and noncoding RNAs, highlighting the potential of microDBiT-FFPE for retrospective clinical studies.

Several limitations warrant consideration. RNA recovery may vary depending on tissue fixation, processing, and storage conditions. Microbial RNA abundance reflects both microbial abundance and transcriptional activity, making these contributions difficult to distinguish. Furthermore, spatial associations between microbial species or between microbial and host transcripts do not necessarily indicate direct biological interactions. Low microbial biomass, potential background contamination, ambiguous read assignment, and shared spatial variation in sequencing depth also warrant consideration, particularly in human specimens. Orthogonal validation, negative controls, improved normalization strategies, and larger clinical cohorts will be important for establishing the robustness and biological relevance of these observations.

Overall, microDBiT-FFPE expands spatial transcriptomics beyond host gene expression to encompass the taxonomic and functional transcriptional landscape of tissue-associated microorganisms. Its compatibility with archival FFPE specimens provides opportunities to leverage existing clinical tissue collections for investigating spatial host–microbiome relationships in health and disease.

## Methods

### Mouse models and tissue collection

#### Gnotobiotic mouse model

Germ-free C57BL/6 mice were maintained in flexible film isolators (Class Biologically Clean, Ltd.) with autoclaved bedding, chow (Teklad 2018S), and water. The germ-free status of the mice was routinely monitored using culture-dependent and culture-independent methods. Gnotobiotic mice were generated by colonizing GF mice with a defined consortium of 22 human gut bacterial species, comprising both Gram-positive and Gram-negative bacteria, as previously described.^14^ Individual bacterial cultures were adjusted to an optical density at 600 nm (OD_600_) of 1.0 and mixed in equal volumes. Each mouse received 200 µL of the freshly prepared bacterial consortium by oral gavage. Two weeks after colonization, mice were euthanized, and colon tissues were collected for FFPE processing.

#### DSS-induced colitis model

Seven-week-old male SPF mice obtained from The Jackson Laboratory were assigned to control and DSS treatment groups. Mice in the DSS group received 2% DSS (TaB Labs, Cat. No. DB001-42) in drinking water for seven days, followed by regular drinking water. Control mice received regular drinking water throughout the experiment. Body weight was monitored every two days, and colitis induction was assessed based on body weight loss, rectal bleeding, and reduced colon length. On day 14, mice were euthanized, and colon tissues were collected for FFPE processing.

#### Mouse tissue preparation

Excised colon tissues were prepared as Swiss rolls to preserve the anatomical organization of the proximal and distal regions, followed by 4% formalin fixation and paraffin embedding. FFPE tissue blocks were sectioned at 10 µm for subsequent microDBiT-FFPE profiling.

#### Ethical approval

All animal experiments were conducted in accordance with institutional guidelines and approved by the Yale University Institutional Animal Care and Use Committee (IACUC; Protocol No. 11513).

### Human patient FFPE specimens and ethics

Two archived human colon formalin-fixed, paraffin-embedded (FFPE) tissue specimens were obtained from Yale Pathology Tissue Services (YPTS), a centralized tissue resource within the Department of Pathology at Yale University that provides de-identified human tissue specimens for research purposes. These specimens were originally collected for clinical diagnostic purposes and subsequently analyzed using microDBiT-FFPE. Tissue collection and research use were approved by the Yale University Institutional Review Board (IRB) and overseen by the Tissue Resource Oversight Committee. All specimens were collected, processed, and handled in compliance with the Health Insurance Portability and Accountability Act (HIPAA), Yale University research policies, Department of Pathology diagnostic requirements, and applicable hospital bylaws.

### microDBiT-FFPE experimental workflow

#### FFPE tissue preparation and deparaffinization

FFPE tissue blocks were sectioned at a thickness of 10 µm and mounted onto super frost glass slides. Tissue sections were first heated at 55–60 °C for 10 min, followed by two successive immersions in xylene for 10 min each. The sections were rehydrated through a descending ethanol series, beginning with two 5-min incubations in absolute ethanol and continuing with 95%, 70%, and 50% ethanol for 5 min each. Following deparaffinization and rehydration, the prepared slides were transferred to a −80 °C freezer for storage until further processing.

#### Tissue pretreatment, bacterial cell wall digestion, and permeabilization

Deparaffinized and rehydrated FFPE tissue sections stored at −80 °C were equilibrated to room temperature. A reaction chamber was mounted over each tissue section for subsequent treatments. The sections were incubated with 200 µL of methacarn (60% methanol, 30% chloroform, and 10% glacial acetic acid, v/v/v) for 20 min to stabilize tissue morphology and subsequently washed twice with deionized water. To facilitate bacterial cell wall digestion and improve RNA accessibility, tissue sections were incubated with 100 µL of freshly prepared lysozyme digestion buffer (20 mg/mL) containing Tris-HCl ( 200 mM) and EDTA (100 mM) at 37 °C for 30 min. The sections were then washed twice with 200 µL of 0.5× DPBS supplemented with RNase inhibitor (DPBS-RI, 0.05 U/µL). Tissue sections were subsequently permeabilized with 200 µL of permeabilization buffer containing 3 mM MgCl₂, 0.01% Tween-20, 10 mM Tris-HCl, 0.01% NP-40, 10 mM NaCl, 1% BSA, 0.001% digitonin, and 0.05 U/µL RNase inhibitor for 20 min. Following permeabilization, the sections were washed twice for 5 min each with 200 µL of wash buffer containing 10 mM Tris-HCl, 10 mM NaCl, 3 mM MgCl₂, 1% BSA, and 0.1% Tween-20.

#### In situ RNA polyadenylation and reverse transcription

To facilitate the capture of bacterial and other non-polyadenylated transcripts, in situ RNA polyadenylation was performed using yeast poly(A) polymerase (Thermo Scientific, Cat. No. 74225Z25KU). Each tissue section was incubated with 100 µL of polyadenylation reaction mixture containing 20 µL of 5× reaction buffer, 5 µL of *E. coli* poly(A) polymerase (5 U/µL), 2.5 µL of 25 mM ATP, 5 µL of murine RNase inhibitor, and 67.5 µL of nuclease-free water at 37 °C for 30 min. Following polyadenylation, the sections were washed twice with 200 µL of 0.5× DPBS-RI and once with 200 µL of deionized water. In situ reverse transcription (RT) was subsequently performed using a combination of oligo(dT) and random primers to enable broad RNA capture. The RT reaction mixture (62.5 µL) contained 12.5 µL of 5× RT buffer, 4.5 µL of RNase-free water, 0.4 µL of RNase inhibitor, 0.8 µL of SUPERase•In RNase inhibitor (0.05 U/µL), 3.1 µL of 10 mM dNTPs, 6.2 µL of Maxima H Minus Reverse Transcriptase, 25 µL of 0.5× PBS-RI, and 10 µL of a mixture of oligo(dT) and random primers. Tissue sections were incubated at room temperature for 30 min, followed by incubation at 42 °C for 90 min in a humidified chamber. Upon completion of reverse transcription, the sections were rinsed for 5 min with 1× NEBuffer 3.1 supplemented with 1% RNase inhibitor and allowed to air-dry before spatial barcode incorporation.

#### Spatial barcoding through sequential microfluidic ligation

Spatial barcodes were introduced through two sequential rounds of in situ ligation using orthogonally oriented polydimethylsiloxane (PDMS) microfluidic devices. Prior to spatial barcoding, bright-field images of the air-dried tissue sections were acquired using a Leica DMi8 microscope equipped with LAS X software and a 20× objective. A PDMS device for barcode A delivery was aligned over the region of interest under bright-field microscopy and secured to the slide using a custom-designed clamp.

A ligation master mix (462 µL) was prepared by combining 224 µL of RNase-free water, 144 µL of 30% PEG 8000, 57.4 µL of 10× T4 DNA ligase buffer, 29 µL of T4 DNA ligase, 2.2 µL of RNase inhibitor, and 5.4 µL of 5% Triton X-100. Individual barcode A solutions were prepared by mixing 4 µL of the ligation master mix with 1 µL of the corresponding annealed DNA barcode. Each barcode solution was loaded into its designated microfluidic channel and delivered across the tissue section under vacuum. The assembled device was incubated at 37 °C for 30 min in a humidified chamber to facilitate barcode ligation. Following ligation, the clamp and PDMS device were removed, and the tissue section was washed for 5 min with 1× DPBS supplemented with SUPERase•In RNase inhibitor, rinsed twice with deionized water, and air-dried.

For the second round of spatial barcoding, a PDMS device for barcode B delivery was positioned perpendicular to the barcode A channels over the same region of interest. Device alignment was verified by bright-field imaging using a 20× objective, and the assembly was secured with the clamp. Individual barcode B solutions were prepared and delivered using the same procedure as for barcode A. The second ligation reaction was performed at 37 °C for 30 min in a humidified chamber, generating unique combinatorial barcodes at the intersections of the two sets of microfluidic channels. Following the second ligation, the clamp and PDMS device were removed, and the tissue section was washed for 5 min with 1× DPBS supplemented with SUPERase•In RNase inhibitor, rinsed with deionized water, and air-dried.

#### Tissue lysis and crosslink reversal

Following spatial barcoding, a reaction chamber was mounted over the barcoded tissue region and secured with a clamp. The tissue section was incubated with crosslink reversal buffer containing 1 mM EDTA, 0.4 mg/mL proteinase K, 50 mM Tris-HCl, 1% SDS, and 200 mM NaCl at 55 °C for 2 h in a humidified chamber. The resulting tissue lysate was collected into a 1.5-mL DNA LoBind tube and further incubated at 55 °C overnight to facilitate complete tissue digestion and reversal of formalin-induced crosslinks.

#### cDNA purification, template switching, amplification, and rRNA depletion

Following crosslink reversal, tissue lysates containing spatially barcoded cDNA were purified using the DNA Clean & Concentrator-5 Kit (Zymo Research) and eluted in 150 µL of RNase-free water. Biotinylated cDNA was separated from genomic DNA by streptavidin affinity capture. For each sample, 40 µL of Dynabeads MyOne Streptavidin C1 beads were washed three times with 1× binding and washing (B&W) buffer supplemented with 0.05% Tween-20. The beads were resuspended in 150 µL of 2× B&W buffer containing 2.5 µL of SUPERase•In RNase inhibitor and mixed with the purified nucleic acids. Following incubation at room temperature for 1 h with continuous agitation, the beads were collected by magnetic separation. The bead-bound cDNA was retained for subsequent processing, while the unbound genomic DNA fraction was collected separately for downstream library preparation.

Template switching was performed by incubating the cDNA-bound beads in 220 µL of reaction mixture containing nuclease-free water, 30% PEG 8000, 20% Ficoll PM-400, dNTPs, Maxima H Minus Reverse Transcriptase, and template-switching oligonucleotide (TSO). The reaction was incubated at room temperature for 30 min, followed by incubation at 42 °C for 90 min with gentle agitation. Following template switching, the beads were collected by magnetic separation and sequentially washed with 10 mM Tris-HCl containing 0.1% Tween-20 and nuclease-free water. The beads were then resuspended in a PCR reaction mixture containing 2× KAPA HiFi HotStart Master Mix, primers 1 and 2, and RNase-free water. After five cycles of PCR amplification, the beads were removed by magnetic separation, and the amplified cDNA was purified using AMPure XP beads at a 0.8× bead-to-sample volume ratio and eluted in 20 µL of nuclease-free water. To reduce the representation of host rRNA-derived sequences and increase the relative representation of microbial transcripts, the amplified cDNA was subjected to rRNA depletion using the SEQuoia RiboDepletion Kit (Bio-Rad, Cat. No. 17006487) according to the manufacturer’s instructions. Following depletion, 20 µL of the recovered cDNA was further amplified by PCR with EvaGreen fluorescence dye. The number of amplification cycles was determined by real-time fluorescence monitoring, with amplification terminated when the fluorescence intensity reached approximately half of its maximum value. The amplified cDNA was purified using 0.8× AMPure XP beads and eluted in 20 µL of nuclease-free water. The fragment size distribution and quality of the purified cDNA were assessed using an Agilent TapeStation system with D5000 ScreenTape and associated reagents before sequencing library preparation.

#### cDNA library preparation and sequencing

Sequencing libraries were generated from 5 ng of amplified cDNA using PCR-based incorporation of Illumina sequencing adapters. Each 50-µL reaction contained 25 µL of 2× KAPA HiFi HotStart ReadyMix, 1 µL each of 10 µM P5 and P7 primers, and RNase-free water to the final volume. Adapter incorporation was performed for seven PCR cycles, followed by purification with 0.8× AMPure XP beads. The resulting libraries were eluted in 20 µL of nuclease-free water and evaluated for fragment size distribution and concentration using an Agilent TapeStation system. Libraries passing quality control were subsequently subjected to paired-end sequencing (150 bp × 2) on an Illumina NovaSeq X Plus platform.

#### Bulk metagenomic sequencing of mouse intestinal contents

Intestinal contents were collected immediately after euthanasia and stored at −80 °C until DNA extraction. Microbial genomic DNA was extracted using the QIAamp PowerFecal Pro DNA Kit (QIAGEN, Cat. No. 51804) with minor modifications to the manufacturer’s protocol. Briefly, approximately 100 mg of intestinal contents was transferred into a PowerBead Pro tube containing 800 µL of Solution CD1 and homogenized by vortexing at maximum speed for 10 min using a horizontal vortex adapter. Following centrifugation at 15,000 × g for 1 min, 600 µL of the supernatant was mixed with 200 µL of Solution CD2. After mixing and centrifugation, up to 700 µL of the clarified supernatant was combined with 600 µL of Solution CD3 and loaded onto an MB Spin Column in two successive loading steps. The column was sequentially washed with 500 µL of Solution EA and 500 µL of Solution C5, followed by centrifugation at 16,000 × g for 2 min to remove residual wash buffer. Genomic DNA was eluted in 100 µL of Solution C6, and DNA integrity was assessed using an Agilent TapeStation system with Genomic DNA ScreenTape.

Bulk metagenomic sequencing libraries were prepared using the Illumina DNA Prep Kit according to the manufacturer’s instructions. For each sample, up to 500 ng of genomic DNA was fragmented and adapter-tagged using bead-linked transposomes (BLT) and Tagmentation Buffer 1 (TB1) at 55 °C for 15 min. Tagmentation was terminated by adding Tagment Stop Buffer (TSB), followed by incubation at 37 °C for 15 min. The transposome-bound DNA fragments were collected by magnetic separation and washed twice with Tagment Wash Buffer. The washed beads were directly subjected to PCR amplification and sample indexing using Illumina DNA UD Indexes Set A. Amplified libraries were purified by double-sided size selection using Illumina purification beads and eluted in 50 µL of nuclease-free water. Library quality and fragment size distributions were assessed using an Agilent TapeStation system with D5000 ScreenTape. Libraries that passed quality control were sequenced on an Illumina NovaSeq X Plus platform with 150-bp paired-end reads (2 × 150 bp).

#### H&E staining

Hematoxylin and eosin (H&E) staining of adjacent tissue sections was conducted by Yale Pathology Tissue Services at Yale School of Medicine in accordance with institutional standard operating procedures and Clinical Laboratory Improvement Amendments (CLIA)-certified laboratory protocols. Histological images were subsequently acquired using a Leica DMi8 microscope equipped with LAS X imaging software, with acquisition parameters adjusted as appropriate for tissue visualization.

#### 16S rRNA FISH protocol

FISH targeting bacterial 16S rRNA was performed on deparaffinized and rehydrated FFPE colon tissue sections using Eubacteria FISH probe-Cy3 (MBD0033, Sigma) according to the manufacture protocol. Tissue sections were incubated with the probe in hybridization buffer at 46 °C for 2 hours. Following hybridization, unbound probes were removed using wash buffer. Sections were counterstained with ProLong™ Gold Antifade Mountant with DNA Stain DAPI (P36931, Thermofisher), mounted, and imaged using using a Leica DMi8 microscope equipped with LAS X software and a 20× objective. The spatial distribution of bacterial FISH signals was compared with microbial RNA maps generated by microDBiT-FFPE.

### Bioinformatic analysis workflow

#### Microbial taxonomic identification

For samples with an undefined microbial composition, microbial species identification was performed using a taxonomic classification pipeline based on Kraken2^16^. To minimize host-derived contamination, sequencing reads were first aligned against the corresponding host reference genome and reads assigned to the host were excluded from subsequent microbial analyses. For transcriptomic datasets, raw RNA-seq reads were initially processed using Cutadapt v4.9^22^ to remove sequencing adapters, trim poly(A) tails, and filter low-quality sequences. Read pairs were excluded if the trimmed R1 sequence was shorter than 18 bp, thereby reducing the potential for ambiguous or nonspecific alignments. The remaining reads were mapped to the host reference genome (GRCm39 for mouse or GRCh38 for human) using STAR v2.7.11b ^23^, and reads that failed to align were collected for downstream microbial classification.

To establish a preliminary microbial taxonomic profile, host-depleted sequencing reads were analyzed using Kraken2 against the Standard bacterial and archaeal database released on October 15, 2025^24^. For each dataset, the top species receiving the greatest numbers of Kraken2-assigned reads were selected as potential microbial candidates for reference genome construction. Species identified independently from metatranscriptomic datasets were consolidated at the sample level. To facilitate consistent comparisons between SPF control and DSS-treated samples, candidate taxa from both experimental groups were further combined into a unified microbial species panel. Genome assemblies corresponding to the selected taxa were obtained from NCBI RefSeq (release 205). Depending on the availability of reference sequences, complete genomes, chromosome-level assemblies, or scaffold-level assemblies were retrieved and assembled into preliminary FASTA reference collections. To reduce potential taxonomic misassignments associated with k-mer-based classification, the candidate species were subjected to an additional validation step based on competitive read alignment. Specifically, host-depleted reads were mapped against a combined reference comprising the corresponding host genome and the genomes of candidate microbial species identified by Kraken2. Alignments were performed using STAR for metatranscriptomic datasets^23,25^. Candidate taxa were further evaluated according to the spatial distribution of their competitively aligned reads. Finally, the microbial reference was refined by prioritizing species previously documented in the corresponding host or intestinal environments, yielding a curated reference database for downstream spatial microbial transcriptomic analyses.

#### Spatial transcriptomic data processing and expression matrix construction

Raw RNA-seq data were subjected to adapter trimming and quality filtering using Cutadapt, following the procedures outlined above^22^. Spatially resolved transcriptomic profiles were subsequently generated using our previously established ASTRO-based computational pipeline^21,26^. Briefly, Read 2 sequences were processed to retrieve UMIs and spatial barcodes according to the sequence configurations provided in **Table S3**. In parallel, Read 1 sequences were mapped to a unified host-microbiome reference using STAR. The composite reference comprised the appropriate host reference (GRCm39 for mouse or GRCh38 for human) and microbial reference genomes from the defined consortium or the Kraken2-guided taxonomic identification workflow. Following alignment, sequencing reads were assigned to their corresponding genes and spatial coordinates based on the extracted barcode information, yielding gene-by-spot expression matrices for subsequent analyses. Spatial positions falling outside the tissue boundaries were removed before downstream transcriptomic analysis.

#### Host cell clustering and annotation

Host spatial transcriptomic data were processed using our previously established computational workflow^14^. Gene expression matrices were normalized using SCTransform v2 (v0.3.5) implemented in Seurat (v4.2.1), with host genes used as reference features for normalization to account for spatial variation in microbial RNA abundance. For host tissue clustering, microbial genes were excluded from the expression matrices. Samples within each experimental dataset were concatenated, and principal component analysis (PCA) was performed on the normalized and scaled host gene expression matrices. The first ten principal components were retained for downstream analysis, followed by batch correction using Harmony (Harmonypy v0.0.5). Uniform manifold approximation and projection (UMAP) was performed for visualization. Cluster-specific differentially expressed genes were identified using the FindMarkers function in Seurat. Cell type-associated clusters were annotated by integrating canonical marker gene expression, cluster-specific transcriptional signatures, spatial localization, and histological morphology. The resulting cluster annotations were mapped onto their corresponding spatial coordinates for visualization and downstream analysis.

#### Spatial correlation analysis of microbial RNA abundance and host gene expression

To examine spatial transcriptional associations between microbial species and host genes, host gene-expression and microbial transcript abundance matrices were integrated based on their shared spatial barcodes, retaining only spots represented in both datasets. Microbial transcripts were aggregated at the species level by matching species-specific prefixes in the feature annotations, and the ten species with the highest transcript abundance were selected for visualization. Prior to statistical analysis, host gene-expression counts and species-level bacterial transcript abundances were transformed using log transformation. Pairwise associations between bacterial species and host genes were quantified across matched spatial spots using Pearson correlation coefficients, with statistical significance evaluated through two-sided correlation tests. To correct for multiple comparisons, nominal P values were adjusted across all tested species-gene combinations using the Benjamini-Hochberg false discovery rate (FDR) method. Significant associations were identified based on an adjusted FDR below 0.05 and analysis-specific thresholds for the absolute correlation coefficient. For downstream visualization, host genes involved in significant associations were ranked according to their strongest absolute correlation with any bacterial species. The highest-ranking host genes, together with the ten most abundant bacterial species, were subsequently displayed in hierarchically clustered heatmaps, with colors indicating the plotted association scores.

### 4.4 Gene Ontology annotation and spatial functional profiling

To characterize the functional profiles of spatially resolved bacterial transcripts, GO annotations (clusterProfiler 4.20.3^27^) were retrieved from species-specific GTF files. GO-related annotation fields were parsed to establish gene-to-GO relationships, and gene identifiers were standardized to ensure consistency with those in the bacterial gene-by-spot UMI count matrices. The curated annotation table was subsequently integrated with the bacterial expression data to assign detected transcripts to their corresponding functional categories. For each GO term, all annotated bacterial genes were identified, and their expression counts were aggregated across individual spatial spots to generate GO term-level UMI abundance profiles. The relative representation of selected GO terms across bacterial species was then calculated from species-level UMI counts and displayed as heatmaps to compare functional transcriptional profiles among microbial taxa. To further investigate the spatial distribution of bacterial functional signatures, representative GO terms with high transcript representation were selected for spatial visualization. Within each spot, UMI counts from bacterial genes associated with a given GO term were summed and assigned to their corresponding tissue coordinates, enabling spatial mapping of GO-associated bacterial transcript signals across the tissue section.

### 4.5 Spatial microbial co-occurrence and co-localization analysis

Spatial associations among microbial species were investigated using a fixed-fixed null-model approach based on their detection patterns across tissue locations. For each sample, the species-by-spot count matrix underwent quality filtering to exclude spatial spots with insufficient sequencing depth or low species richness, as well as microbial taxa with limited abundance or prevalence. The retained counts were subsequently binarized to construct a presence-absence matrix representing the detection status of each species at individual spatial coordinates. Pairwise spatial associations were assessed by calculating Jaccard distances between microbial species based on their binary detection profiles. To determine whether the observed spatial associations deviated from random expectations, null distributions were established using the SIM9 fixed-fixed randomization algorithm, implemented through the sim9_single function in the EcoSimR R package^28^, following the analytical framework previously applied in SAMPL-seq^20^. This permutation strategy maintains the original species occurrence frequencies and the number of detected species per spatial spot, thereby accounting for heterogeneity in species prevalence and local microbial richness. For each sample, 50 randomized presence-absence matrices were generated, with 25,000 swap iterations applied during each randomization. The observed Jaccard distances for individual species pairs were evaluated against their respective null distributions to derive standardized Z-scores and two-sided P values. Statistical significance was assessed after correcting for multiple comparisons using the Benjamini-Hochberg false discovery rate (FDR) procedure, with FDR < 0.05 defining significant species associations. Positive Z-scores were interpreted as greater spatial co-localization than expected under the null model, whereas negative Z-scores indicated preferential spatial segregation.

## Data availability

The bulk metagenomic DNA sequencing and spatial RNA sequencing data generated in this study will be deposited in the NCBI Gene Expression Omnibus (GEO).

## Code availability

Custom scripts for data preprocessing, analysis, and visualization will be made available through GitHub: https://github.com/shujiehe/FFPE-MicroDBiT.

## Acknowledgements

The authors thank the Department of Pathology at Yale School of Medicine and Yale Pathology Tissue Services for their support.

## Funding

This work was supported by the National Institute of General Medical Sciences of the National Institutes of Health through the Maximizing Investigators’ Research Award (MIRA; R35GM150838 to Y.L.).

## Author contributions

Y.L., G.L., and S.H. conceived and designed the study. G.L. and F.G. performed the experiments. S.H., G.L., and Y.L. performed the data analysis. D.S. and N.W.P. designed the bacterial community and generated the gnotobiotic mouse models. F.G. prepared the DSS mouse models. M.M. and H.M. prepared the human colon tissue. F.G., D.W., X.D., L.L., and J.X. contributed to microfluidic chip fabrication and tissue sectioning. S.H. and G.L. wrote the initial manuscript. Y.L. supervised the project. All authors reviewed and approved the final manuscript.

## Competing interests

The authors declare no competing interests.

## References

1 Sanz, Y. et al. The gut microbiome connects nutrition and human health. Nat Rev Gastroenterol Hepatol 22, 534–555 (2025). 10.1038/s41575-025-01077-5

2 Belkaid, Y. & Hand, T. W. Role of the microbiota in immunity and inflammation. Cell 157, 121–141 (2014). 10.1016/j.cell.2014.03.011

3 Gilbert, J. A. et al. Current understanding of the human microbiome. Nat Med 24, 392–400 (2018). 10.1038/nm.4517

4 Wu, F. et al. Modulation of microbial community dynamics by spatial partitioning. Nat Chem Biol 18, 394–402 (2022). 10.1038/s41589-021-00961-w

5 Tropini, C., Earle, K. A., Huang, K. C. & Sonnenburg, J. L. The Gut Microbiome: Connecting Spatial Organization to Function. Cell Host & Microbe 21, 433–442 (2017). 10.1016/j.chom.2017.03.010

6 Bressan, D., Battistoni, G. & Hannon, G. J. The dawn of spatial omics. Science 381, eabq4964 (2023). 10.1126/science.abq4964

7 Saarenpaa, S. et al. Spatial metatranscriptomics resolves host-bacteria-fungi interactomes. Nat Biotechnol 42, 1384–1393 (2024). 10.1038/s41587-023-01979-2

8 Sarfatis, A., Wang, Y., Twumasi-Ankrah, N. & Moffitt, J. R. Highly multiplexed spatial transcriptomics in bacteria. Science 387, eadr0932 (2025). 10.1126/science.adr0932

9 Lotstedt, B., Strazar, M., Xavier, R., Regev, A. & Vickovic, S. Spatial host-microbiome sequencing reveals niches in the mouse gut. Nat Biotechnol 42, 1394–1403 (2024). 10.1038/s41587-023-01988-1

10 Shi, H. et al. Highly multiplexed spatial mapping of microbial communities. Nature 588, 676–681 (2020). 10.1038/s41586-020-2983-4

11 Cao, Z. et al. Spatial profiling of microbial communities by sequential FISH with error-robust encoding. Nat Commun 14, 1477 (2023). 10.1038/s41467-023-37188-3

12 Liao, Y. et al. Spatial Total RNA Sequencing of Formalin-Fixed Paraffin-Embedded Tissue by spRandom-seq. Small 22, e74487 (2026). 10.1002/smll.74487

13 Zhang, S. et al. Highly Sensitive Spatial Host-Microbiome Transcriptomics in FFPE Tissues via Iterative Hydrogel Expansion. Advanced Science 13, e77219 (2026). 10.1002/advs.77219

14 Tao, B. et al. Spatially resolved host and microbiota RNA profiling in the mouse gut using microDBiT. Nature Communications 17 (2026). 10.1038/s41467-026-78852-8

15 Kuchina, A. et al. Microbial single-cell RNA sequencing by split-pool barcoding. Science 371 (2021). 10.1126/science.aba5257

16 Wood, D. E., Lu, J. & Langmead, B. Improved metagenomic analysis with Kraken 2. Genome Biol 20, 257 (2019). 10.1186/s13059-019-1891-0

17 de Oliveira, S. et al. Acetate-FFAR2 signaling induces neutrophil-derived IL-22 to protect against colitis. Proc Natl Acad Sci U S A 123, e2606185123 (2026). 10.1073/pnas.2606185123

18 Cassol, I., Ibanez, M. & Bustamante, J. P. Key features and guidelines for the application of microbial alpha diversity metrics. Sci Rep 15, 622 (2025). 10.1038/s41598-024-77864-y

19 Bostick, J. W. et al. Dichotomous regulation of group 3 innate lymphoid cells by nongastric Helicobacter species. Proc Natl Acad Sci U S A 116, 24760–24769 (2019). 10.1073/pnas.1908128116

20 Richardson, M. et al. SAMPL-seq reveals micron-scale spatial hubs in the human gut microbiome. Nat Microbiol 10, 527–540 (2025). 10.1038/s41564-024-01914-4

21 Bai, Z. et al. Spatially exploring RNA biology in archival formalin-fixed paraffin-embedded tissues. Cell 187, 6760–6779 e6724 (2024). 10.1016/j.cell.2024.09.001

22 Martin, M. CUTADAPT removes adapter sequences from high-throughput sequencing reads. EMBnet journal 17 (2011).

23 Dobin, A. et al. STAR: ultrafast universal RNA-seq aligner. Bioinformatics 29, 15–21 (2013). 10.1093/bioinformatics/bts635

24 Wood, D. E., Lu, J. & Langmead, B. Improved metagenomic analysis with Kraken 2. Genome Biology 20, 257 (2019). 10.1186/s13059-019-1891-0

25 Vasimuddin, M., Misra, S., Li, H. & Aluru, S. in 2019 IEEE International Parallel and Distributed Processing Symposium (IPDPS) 314–324 (2019).

26 Zhang, D. et al. ASTRO: Automated Spatial-Transcriptome whole RNA Output. Bioinformatics 42 (2026). 10.1093/bioinformatics/btaf688

27 Yu, G., Wang, L.-G., Han, Y. & He, Q.-Y. clusterProfiler: an R package for comparing biological themes among gene clusters. OMICS: A Journal of Integrative Biology 16, 284–287 (2012). 10.1089/omi.2011.0118

28 Gotelli, N. J. Null Model Analysis of Species Co-Occurrence Patterns. Ecology 81, 2606–2621 (2000). 10.1890/0012-9658(2000)081[2606:Nmaosc]2.0.Co;2

